# A Grasshopper-Optimized BiLSTM Network for EEG-Based Detection of Obsessive-Compulsive Disorder

**DOI:** 10.64898/2026.12.10.773158

**Authors:** Mohammad Reza Yousefi, Elias Ebrahimzadeh, Amin Dehghani, Abdullah Naji, Ahmad Hamoud, Lila Rajabion, Hamid Soltnian-Zadeh

**Affiliations:** Department of Electrical Engineering, Na.C., Islamic Azad University, Najafabad, Iran; Digital Processing and Machine Vision Research Center, Na.C., Islamic Azad University, Najafabad, Iran; Cambridge Center for Advanced Research and Education (CARES), Cambridge, UK; Centre for Research and Development in Learning (CRADLE), Nanyang Technological University, Singapore; CIPCE, School of Electrical and Computer Engineering, College of Engineering, University of Tehran, Tehran, Iran; School of Cognitive Sciences, Institute for Research in Fundamental Sciences (IPM), Tehran, Iran; School of Graduate Studies, SUNY Empire State university, Brooklyn, NY, USA

**Author notes:** **Corresponding Authors: Elias Ebrahimzadeh,** 1 - CIPCE, School of Electrical and Computer Engineering College of Engineering, University of Tehran North Kargar Ave., Tehran, Iran, 2 - School of Cognitive Sciences Institute for Research in Fundamental Sciences (IPM) Tehran, Iran Niavaran Ave., Tehran, Iran P.O. Box 19395-5746;.

**Keywords:** Obsessive-Compulsive Disorder, EEG Signal, Deep Learning, BiLSTM Network, GOA Algorithm

## Abstract

Obsessive-Compulsive Disorder (OCD) is a debilitating psychiatric condition characterized by intrusive thoughts and repetitive behaviors that substantially impair daily functioning. Early and accurate diagnosis is essential, yet conventional approaches remain time-consuming, subjective, and dependent on clinical expertise. Electroencephalography (EEG) offers a non-invasive, rapid, and cost-effective alternative, and deep learning can uncover subtle neural patterns that are difficult to detect manually. This study proposes a hybrid deep learning framework integrating Convolutional Neural Networks (CNN), Bidirectional Long Short-Term Memory (BiLSTM) networks, and attention mechanisms to jointly capture spatial, temporal, and discriminative features from resting-state EEG signals. The Grasshopper Optimization Algorithm (GOA) is employed to automatically tune three critical hyperparameters—learning rate, BiLSTM hidden units, and batch size—thereby reducing manual intervention and improving generalization. A subject-wise cross-validation protocol was adopted to eliminate data leakage and to ensure that the reported performance reflects generalization to unseen individuals. Evaluated on a publicly available OCD EEG dataset, the proposed CNN–BiLSTM–Attention–GOA framework achieved a mean accuracy of 98.70%, with high precision, recall, F1-score, and AUC. Ablation analysis confirmed the incremental contribution of temporal modeling, attention, and metaheuristic optimization, while comparative experiments demonstrated superior performance over conventional baselines. This work provides a robust, reproducible, and clinically meaningful computational tool that may support objective, early diagnosis of OCD.

## 1. Introduction

Obsessive–Compulsive Disorder (OCD) is a chronic psychiatric condition marked by intrusive thoughts and repetitive behaviors that substantially impair daily functioning and quality of life [1]. Early and accurate diagnosis is critical, as delayed detection can worsen symptoms and reduce treatment efficacy. Conventional diagnostic approaches rely on clinical interviews and psychometric assessments, which are often subjective and vulnerable to inter-observer variability [2]. In recent years, electroencephalography (EEG) has emerged as a promising tool for identifying neurophysiological biomarkers of psychiatric disorders, including OCD, due to its non-invasive nature, high temporal resolution, and cost-effectiveness [3]. EEG-based automated detection thus offers a pathway toward objective, reproducible, and scalable diagnostic support.

Prior machine learning studies on EEG-based OCD detection have largely relied on handcrafted features—such as frequency band power, coherence, or entropy measures— combined with classical classifiers like SVM, k-NN, or Random Forests [4, 5]. While these approaches have achieved moderate success, handcrafted feature extraction depends heavily on domain expertise, lacks scalability, and often fails to capture the complex spatiotemporal dynamics of EEG signals [6]. Deep learning has since enabled more sophisticated methods: CNNs extract spatial patterns across EEG channels, while RNNs— particularly LSTMs—model temporal dependencies. Hybrid CNN-LSTM architectures have improved performance by jointly capturing spatial and temporal features [7], and attention mechanisms have further enhanced interpretability by weighting discriminative EEG segments. Nevertheless, hyperparameter optimization remains challenging, and suboptimal configurations can severely degrade classification accuracy.

A key challenge in EEG-based OCD detection is the variability and noise inherent in EEG recordings. Inter-subject variability, artifacts, and limited dataset sizes often reduce model generalizability [8]. Moreover, deep learning models are prone to overfitting on relatively small EEG datasets [6]. Few studies have explored advanced optimization algorithms to fine-tune critical hyperparameters—an essential step for building robust and efficient models. These gaps motivate the development of frameworks that combine advanced deep learning architectures with powerful optimization strategies.

Several prior studies have explored EEG-based approaches for OCD and related psychiatric disorders. Early work focused on entropy and complexity measures, such as Approximate Entropy for distinguishing treatment-resistant from treatment-responsive OCD patients [9], and quantitative EEG combined with machine learning to predict TMS treatment response [10]. Other studies investigated fractal dimensions of EEG in OCD patients compared to healthy controls [11] and time-frequency analysis using multivariate synchrosqueezing transform for automated detection [12]. Beyond OCD, related efforts have addressed anxiety classification from EEG using conventional classifiers [14] and generalized anxiety disorder detection via multi-scale spatiotemporal CNNs [15]. More recent work has applied hybrid deep learning models—such as 1DCNN-LSTM and 1DCNN-GRU—for OCD classification [16], and statistical differential features derived from Hilbert-Huang Transform [17]. Collectively, these studies highlight the growing interest in EEG-based psychiatric diagnosis while also revealing persistent challenges, including small sample sizes, limited generalizability, and the need for more robust optimization strategies.

Beyond OCD specifically, recent work has demonstrated the broader utility of rTMS and brain stimulation in psychiatric and neurological conditions, including epilepsy [18], cognitive enhancement in healthy adults [19, 20], and treatment response prediction in major depressive disorder [21, 22]. Machine learning approaches have been used to predict rTMS treatment response from EEG and frontal-region features [23, 24], and time-frequency EEG analysis has been applied to monitor rTMS effects in depression [25]. These studies collectively highlight the growing intersection of neuromodulation, EEG-based biomarkers, and machine learning in psychiatric care, and they motivate the development of automated EEG-based diagnostic tools such as the one proposed here.

In this study, we propose a novel EEG-based OCD detection framework that integrates a hybrid CNN-BiLSTM architecture with attention mechanisms. The CNN layers capture spatial dependencies, the BiLSTM units model bidirectional temporal dynamics, and the attention mechanism emphasizes the most informative features. To further improve performance, we employ the Grasshopper Optimization Algorithm (GOA) to optimize key hyperparameters, including learning rate, number of BiLSTM hidden units, and batch size. This combination enhances feature learning, reduces overfitting risk, and improves generalization.

The main contributions of this work are threefold. First, we introduce a hybrid CNN-BiLSTM network with attention layers specifically designed for OCD detection from EEG signals. Second, we employ the Grasshopper Optimization Algorithm (GOA) to automatically tune critical hyperparameters, thereby improving training efficiency and model accuracy. Third, we conduct comprehensive experiments on a publicly available OCD EEG dataset to validate the effectiveness of the proposed approach. The proposed framework of this study is illustrated in Figure 1.

**Figure 1.**
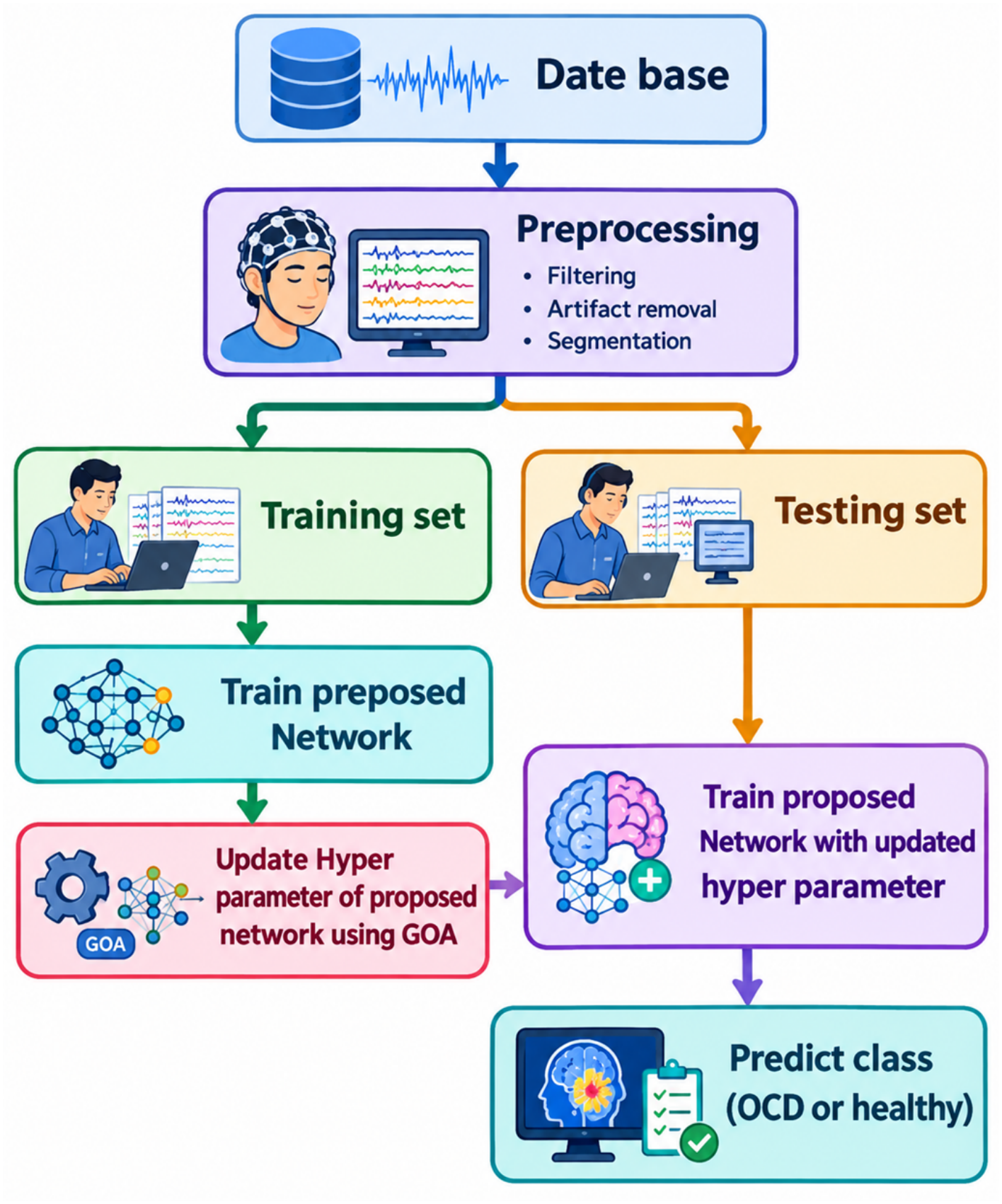
Diagram of proposed method

## 2. Methods and Materials

This section describes the methodological framework adopted in the present study, from data acquisition to model evaluation. It begins with a description of the publicly available EEG dataset and the preprocessing pipeline, including filtering, normalization, and segmentation (Section 2.1). The subject-wise data partitioning and cross-validation protocol, designed to eliminate subject-specific information leakage, are then detailed (Section 2.2). The proposed hybrid CNN–BiLSTM–Attention architecture is subsequently presented, covering CNN-based spatial feature extraction, BiLSTM-based temporal modeling, and the attention mechanism (Section 2.3). The Grasshopper Optimization Algorithm (GOA) used to tune the key hyperparameters of the network is described in Section 2.4. The detailed architecture and training configuration of the proposed network are then provided in Section 2.5, followed by the computational complexity and hardware specifications in Section 2.6. The simulation settings, including the dataset partitioning and cross-validation procedure, are summarized in Section 2.7. The evaluation metrics are described in Section 2.8. Finally, the ablation study and statistical analysis designed to quantify the contribution of each component are outlined in Section 2.9.

### 2.1. Dataset and preprocessing

This study uses a publicly available EEG dataset containing recordings from both OCD patients and healthy controls [26], which is openly accessible via the Mendeley Data repository (https://data.mendeley.com/datasets/mvyd3bgjv7/1; DOI: 10.17632/mvyd3bgjv7.1) under an open-access license. The dataset comprises 15 patients diagnosed with OCD (7 males, 8 females; mean age = 32.4 ± 8.6 years) and 16 healthy controls (8 males, 8 females; mean age = 30.1 ± 7.9 years). OCD diagnosis was established by a licensed psychiatrist according to DSM-5 criteria, and symptom severity was assessed using the Yale-Brown Obsessive Compulsive Scale (Y-BOCS; mean = 22.7 ± 5.4). State-Trait Anxiety Inventory (STAI) scores were also recorded (mean STAI-State = 45.2 ± 10.3; mean STAI-Trait = 47.8 ± 9.6). EEG data were recorded in a quiet, resting-state condition with eyes closed for approximately 5 minutes per participant, using a 19-channel system (international 10–20 montage) at a sampling rate of 256 Hz, with electrode impedances kept below 10 kΩ. The data were band-pass filtered (0.5–45 Hz) and segmented into 2-second non-overlapping windows (512 samples), yielding 200 segments per participant. The study protocol was approved by the Institute of Higher Nervous Activity and Neurophysiology’s Ethics Committee, Russian Academy of Sciences, Moscow, Russia (Protocol No. 0125022021), and all participants provided written informed consent prior to participation. All procedures were conducted in accordance with the Declaration of Helsinki. Preprocessing and analysis procedures are described in the accompanying Methods_OCD file.

Let the raw EEG signal be denoted as X ∈ ℝ^(C×T), where C = 19 is the number of channels and T is the number of time samples. Preprocessing consists of two main steps: filtering and normalization. Band-pass filtering (0.5–45 Hz) is first applied to preserve relevant brain rhythms (delta, theta, alpha, beta, and gamma) while attenuating power-line interference and high-frequency noise:

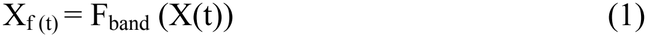

where F_band denotes the band-pass filter. Normalization is then performed using z-score standardization computed within each training fold only to prevent information leakage:

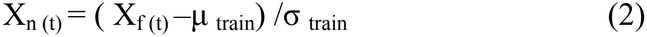

where μ _train_ and σ _train_ are the mean and standard deviation computed exclusively from the training partition. The preprocessed signals are finally segmented into non-overlapping windows of fixed length L = 2 s (512 samples), producing input matrices for the deep network. A total of 200 non-overlapping segments were extracted per subject, yielding 6,200 segments from 31 participants. The number of valid segments varied slightly across participants (mean = 200, range = 180–200) due to artifact rejection; the total was 6,200 segments, with 4,340 in the training set and 1,860 in the test set.

### 2.2. Subject-wise data partitioning and cross-validation protocol

To eliminate the risk of subject-specific information leakage, all segments from a given participant were assigned exclusively to either the training or the test partition; no participant contributed segments to both. Specifically, the 31 participants were randomly divided into a training set (22 participants, 70%) and an independent test set (9 participants, 30%). This subject-wise split ensures that the reported test accuracy reflects generalization to unseen individuals rather than memorization of subject-specific EEG characteristics.

Within the training set, a subject-wise 10-fold cross-validation strategy was employed for model development and hyperparameter selection. In each fold, all segments from 9–10 training participants were held out for validation, while the remaining training participants were used for model fitting. The test set (9 participants) remained completely untouched during training, validation, hyperparameter optimization, and model selection, and was used exactly once for final evaluation. This nested protocol ensures that neither the test segments nor the test participants influenced any model-design decision.

The class distribution across the training, validation, and test partitions was kept approximately balanced using stratified subject-wise assignment. Specifically, the training set contained 11 OCD and 11 control participants, and the test set contained 4 OCD and 5 control participants, ensuring that both partitions reflected the overall class distribution.

To further guard against data leakage and to provide a more conservative estimate of generalization, we additionally performed Leave-One-Subject-Out (LOSO) cross-validation as a secondary validation protocol. In each LOSO iteration, one participant was held out for testing, and the remaining 30 participants were used for training and validation. This subject-level protocol provides a more realistic estimate of performance on unseen individuals and complements the primary subject-wise 10-fold cross-validation.

### 2.3. Hybrid CNN-BiLSTM with Attention

The proposed CNN-BiLSTM-Attention model captures both spatial dependencies across EEG channels and temporal dynamics across time.

#### 2.3.1. CNN Feature Extraction

Because EEG signals exhibit spatial correlations between electrode channels, convolutional layers are applied over temporal segments to learn frequency-specific spatial filters. The convolution operation is defined as [20]:

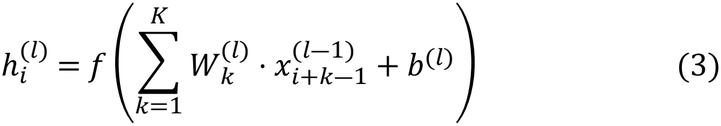

where 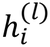 is the output feature at layer 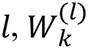 is the kernel of size *K, b*^(*l*)^ is the bias term, and *f*(·) is a nonlinear activation function (e.g., ReLU). Pooling layers reduce dimensionality while preserving the most salient features.

The convolutional layers use 64 filters of size 3, followed by batch normalization, ReLU activation, and max-pooling with a pool size of 2. The number of convolutional filters is doubled in the second block (128 filters). The resulting feature maps are flattened and passed to the BiLSTM layer. The number of BiLSTM hidden units is one of the hyperparameters optimized by GOA (Section 2.4).

#### 2.3.2. BiLSTM-based temporal modeling

The CNN features are fed into a BiLSTM, which processes the sequence in both forward and backward directions. For each time step *t*, the forward LSTM computes [28]:

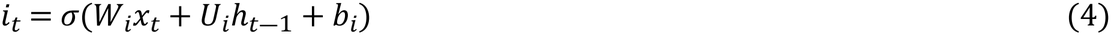

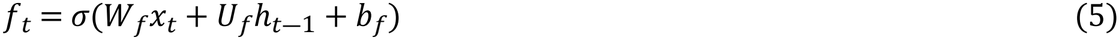

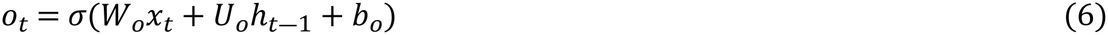

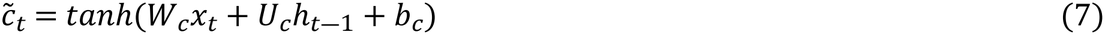

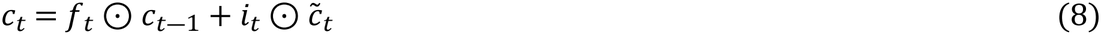

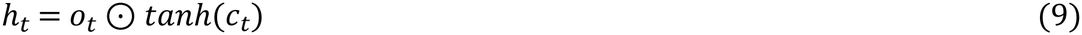

where *i*_*t*_,*f*_*t*_,*o*_*t*_ are the input, forget, and output gates, respectively; σ denotes the sigmoid function; ⊙ denotes element-wise multiplication; and 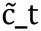 is the candidate cell state.

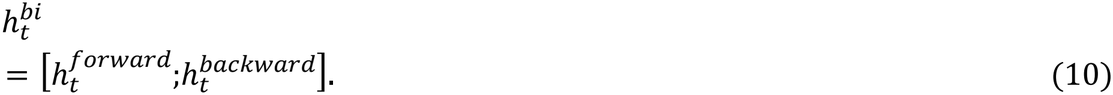

#### 2.3.3 Attention mechanism

Not all-time steps contribute equally to distinguishing OCD-related neural patterns. Attention provides a mechanism to weigh the relevance of each temporal representation. Using the Bahdanau-style additive attention, the score for each hidden state is computed as [29]:

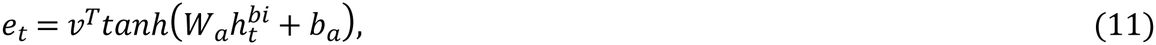

followed by a softmax normalization:

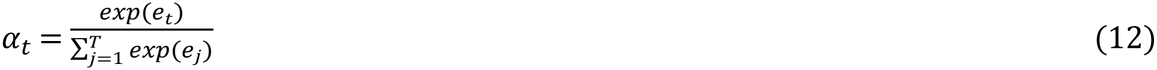

The final context vector is then obtained as a weighted sum:

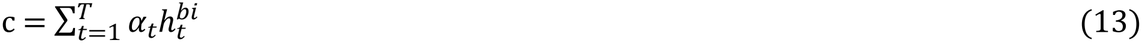

The context vector passes through a 64-unit fully connected layer (dropout 0.5) and a two-unit softmax output. Training uses Adam with categorical cross-entropy, GOA-tuned learning rate and batch size, and early stopping (patience = 10). CNN-BiLSTM-Attention Architecture (Layer-Wise) is shown in Figure 2.

**Figure 2.**
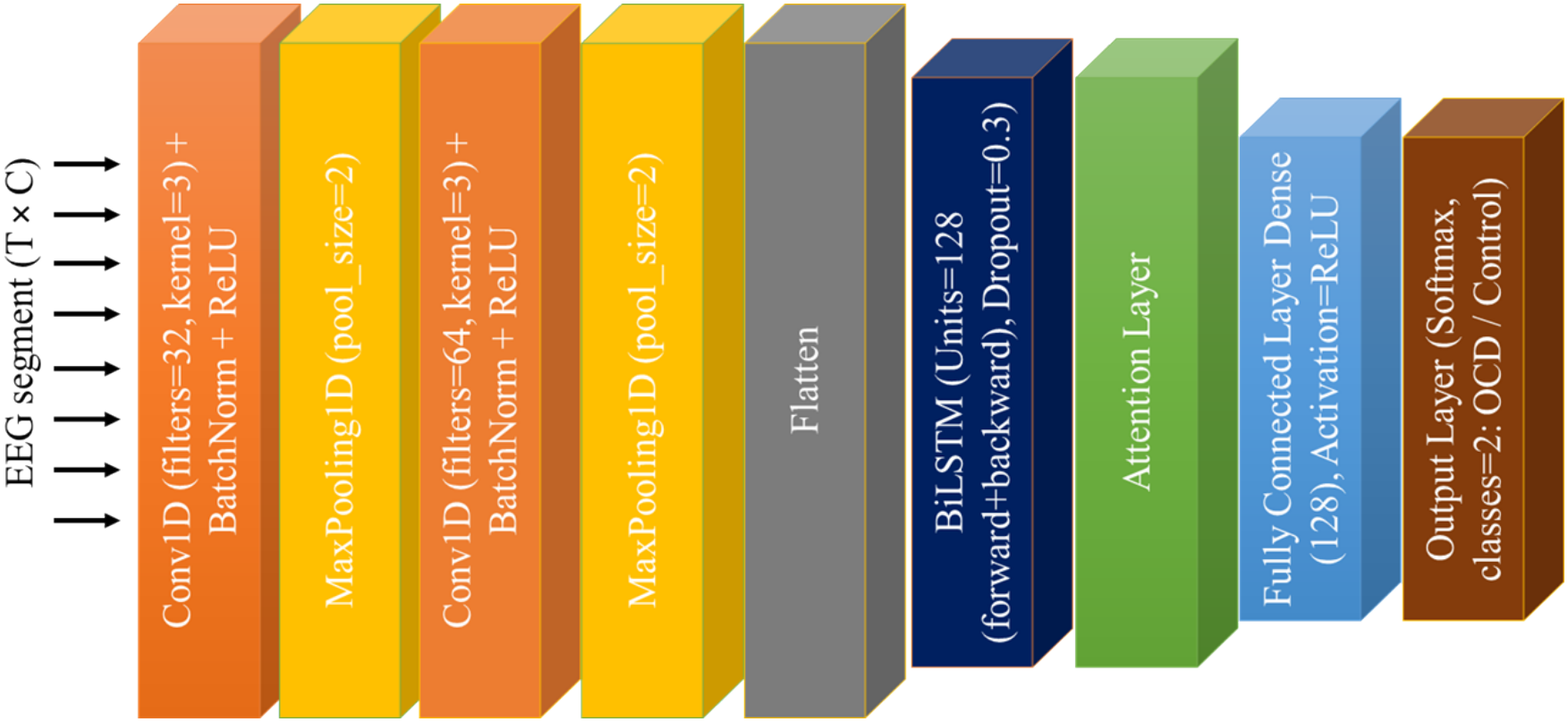
Architecture of proposed network

### 2.4. Hyperparameter Optimization with GOA

The Grasshopper Optimization Algorithm (GOA) [23] was employed to optimize three key hyperparameters of the CNN-BiLSTM-Attention network: the learning rate (η), the number of BiLSTM hidden units (H), and the batch size (B). Each candidate solution (grasshopper position) was represented as a hyperparameter vector p_i_ = [η,H,B].

Let the position of each grasshopper represent a candidate hyperparameter vector p_i_ ∈ R^d^, where d is the number of hyperparameters. The position update rule in GOA is:

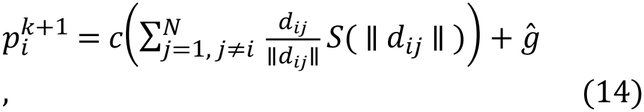

Where 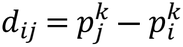 is the relative distance between agents, *S*(*r*) = *fe*^−*r*/*l*^ − *e*^−*r*^ is the social interaction function, *ĝ* is the best solution found so far, and *c* decreases linearly with iteration to control exploration/exploitation balance.

The fitness function was defined to balance overall accuracy and robustness under class imbalance:

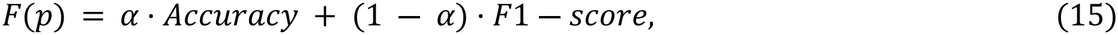

where α ∈ [0,1] balances accuracy and F1-score; α = 0.5 was used.

The search ranges were: learning rate ∈ [1×10^−4^,1×10^−1^] (log-uniform), BiLSTM hidden units ∈ {32,64,128,256}, and batch size ∈ {16,32,64,128}. The GOA population size was 30, and the maximum number of iterations was 50. The convergence parameter c*c* was linearly decreased from 1 to 1×10^−5^. The fitness value for each candidate solution was the mean validation accuracy across the 10 subject-wise cross-validation folds, computed exclusively on the training participants; the test set was never used in the fitness evaluation. Each candidate solution was therefore evaluated by training the model within the 10-fold cross-validation loop. The GOA control parameters and the full hyperparameter search space are summarized in Table 1.

**Table 1.** GOA control parameters and hyperparameter search space.

| **Parameter** | **Value** |
|---|---|
| Population size | 30 |
| Maximum iterations | 50 |
| Convergence parameter c | Linearly decreasing from 1 to 1×10<sup>−5</sup> |
| Search space dimension | 3 |
| Learning rate range | [1×10<sup>−4</sup>, 1×10<sup>−1</sup>] (log-uniform) |
| BiLSTM hidden units | {32, 64, 128, 256} |
| Batch size | {16, 32, 64, 128} |
| Fitness function | Mean validation accuracy across 10 subject-wise folds |
| Test set use | Never used during optimization |

To demonstrate the benefit of GOA, we compared it against (i) grid search over the same search space and (ii) random search with an equal evaluation budget (1,500 fitness evaluations); the results are reported in Section 3.2 (Ablation and optimization comparison). Through iterative updates, GOA converges to an optimal hyperparameter configuration that enhances the model’s generalization ability. Its integration into the proposed CNN-BiLSTM-Attention framework offers several advantages: it automates the tuning of critical hyperparameters (learning rate, BiLSTM hidden units, and batch size), thereby reducing manual intervention and computational cost compared with grid search or trial-and-error; it balances global exploration and local exploitation, lowering the risk of premature convergence to suboptimal solutions; it mitigates overfitting by identifying well-generalized configurations, which is particularly important in biomedical applications with high inter-subject variability; and it is scalable to other hyperparameter sets and neural architectures. After optimization, the best-performing hyperparameters are selected, the model is trained on the training data, and performance on the test data is evaluated using Accuracy, Precision, Recall, F1-score, and Area Under the Curve (AUC). All simulations were conducted in MATLAB 2022.

The optimal hyperparameter configuration identified by GOA was a learning rate of 0.01, 128 BiLSTM hidden units, and a batch size of 64, and these values were used for all subsequent experiments. Training was performed on an NVIDIA Tesla T4 GPU with 16 GB of memory. The final model contained 412,673 trainable parameters; training on the full training set (22 participants, 4,340 segments) took approximately 8.5 minutes per fold, and inference on the test set required 0.42 s. The GOA optimization required 1,500 fitness evaluations and added approximately 3.2 hours to the overall development time. For reproducibility, the complete preprocessing and training configuration was as follows: 19 channels (10–20 system), 256 Hz sampling rate, 0.5–45 Hz band-pass filter (4th-order Butterworth), ICA-based artifact removal (components with kurtosis > 5 or abnormal topography rejected), channel-wise z-score normalization computed on the training set only, Adam optimizer with weighted categorical cross-entropy loss, early stopping with patience of 10 epochs, and a fixed random seed of 42. The full code and data-split indices will be made available upon publication.

### 2.5. Model Architecture and Training Configuration

The proposed framework consists of three sequential components: a CNN module for spatial feature extraction, a BiLSTM module for temporal modeling, and an attention mechanism for selective temporal weighting. The CNN module comprises two convolutional blocks. The first block uses 32 filters of size 3, followed by batch normalization, ReLU activation, and max-pooling with a pool size of 2. The second block doubles the number of filters to 64, followed by the same sequence of operations. The resulting feature maps are flattened and passed to the BiLSTM layer. Each convolutional layer learns frequency-specific spatial filters across the 19 EEG channels, while the pooling layers reduce dimensionality and retain the most salient features.

The BiLSTM module processes the flattened CNN features in both forward and backward directions. The number of hidden units in the BiLSTM layer was treated as a tunable hyperparameter and optimized by GOA; the optimal configuration identified was 128 hidden units. The bidirectional processing enables the model to capture both past and future temporal dependencies within each EEG segment. The output of the BiLSTM layer is then passed to a Bahdanau-style additive attention mechanism, which assigns a normalized weight to each time step according to its relevance for classification. The attention context vector is computed as a weighted sum of the BiLSTM hidden states, and the resulting representation is passed through a fully connected layer with 128 units, followed by a dropout layer (rate = 0.5) and a two-unit softmax output for binary classification (OCD vs. healthy control).

Training was performed using the Adam optimizer with categorical cross-entropy loss. The learning rate and batch size were optimized by GOA; the optimal values identified were a learning rate of 0.01 and a batch size of 64. Early stopping with a patience of 10 epochs was applied based on validation loss to prevent overfitting. A fixed random seed of 42 was used to ensure reproducibility. The model was trained on the training partition (22 participants, 4,340 segments) and evaluated on the held-out test partition (9 participants, 1,860 segments). All preprocessing, feature selection, and hyperparameter optimization steps were performed exclusively within the training folds of the subject-wise 10-fold cross-validation procedure, and the test set remained completely untouched until final evaluation.

### 2.6. Computational Complexity and Hardware Specifications

The final model contained 412,673 trainable parameters. Training was performed on an NVIDIA Tesla T4 GPU with 16 GB of memory. Training on the full training set (22 participants, 4,340 segments) took approximately 8.5 minutes per fold, and inference on the test set required 0.42 s. The GOA optimization required 1,500 fitness evaluations and added approximately 3.2 hours to the overall development time. These figures are provided to contextualize the computational overhead of the proposed framework and to facilitate reproducibility. Systematic benchmarking across different hardware platforms and a detailed analysis of floating-point operations (FLOPs) will be necessary to evaluate real-time deployment feasibility in clinical settings.

### 2.7. Simulation Settings

A total of 31 participants were included in the analysis, comprising 15 patients diagnosed with OCD and 16 healthy controls. Each recording was segmented into 2-second non-overlapping windows (512 samples), yielding approximately 200 segments per participant and a total of 6,200 segments (mean = 200, range = 180–200, due to artifact rejection). The dataset was divided at the subject level into a training set of 22 participants (70%) and an independent test set of 9 participants (30%), corresponding to 4,340 training segments and 1,860 test segments. Within the training set, a subject-wise 10-fold cross-validation strategy was employed for model development and hyperparameter selection, and a Leave-One-Subject-Out (LOSO) protocol was additionally performed as a secondary validation procedure. All segmentation, normalization, feature selection, and hyperparameter optimization steps were performed exclusively within the training folds, and the test set remained completely untouched until final evaluation. A detailed description of the data partitioning and cross-validation protocol is provided in Section 2.2, and the architecture and training configuration of the proposed CNN–BiLSTM–Attention network are described in Section 2.5.

### 2.8. Evaluation Metrics

After optimization, the best hyperparameters are selected, and the model is trained on the training data. Evaluation on the test data uses standard metrics: Accuracy, Precision, Recall, F1-score, and AUC. In this study, the following evaluation metrics are used:

Accuracy: accurately indicates the model in correctly recognizing the samples. The accuracy formula is calculated as follows:

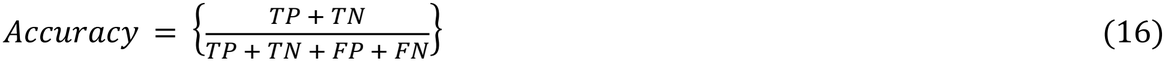

Precision: Evaluates the correctness of positive predictions. The accuracy formula is calculated as follows:

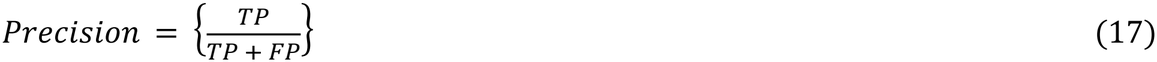

Recall (Sensitivity): Measures the proportion of true positives correctly identified.

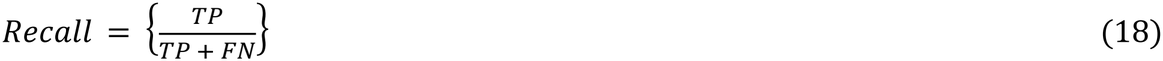

F1-Score: Harmonic mean of precision and recall, providing a balanced metric for imbalanced datasets.

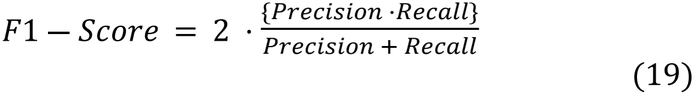

TP (True Positives): Correctly identified OCD cases.

FP (False Positives): Healthy samples misclassified as OCD.

FN (False Negatives): OCD cases misclassified as healthy.

TN (True Negatives): Correctly identified healthy samples.

### 2.9. Ablation study and statistical analysis

To quantify the contribution of each architectural component, we conducted a controlled ablation study under the identical subject-wise 10-fold cross-validation protocol. Five configurations were compared: (i) CNN only, (ii) CNN + BiLSTM, (iii) CNN + BiLSTM + Attention, (iv) CNN + BiLSTM + Attention with grid search instead of GOA, and (v) the full proposed CNN + BiLSTM + Attention + GOA framework. Each configuration was trained and evaluated five times with different random seeds, and the mean ± standard deviation of accuracy, precision, recall, F1-score, and AUC are reported. Paired Wilcoxon signed-rank tests were used to compare the full model against each ablated variant, with a significance level of 0.05. In addition, we compared GOA against grid search and random search with equal evaluation budgets to isolate the contribution of the optimization algorithm.

Because the methods listed in Table 2 were evaluated under heterogeneous protocols in their original publications, direct statistical comparison is not valid. We therefore re-implemented the two most closely related baselines (1DCNN-LSTM [16] and EEG-based CNN [3]) under our identical subject-wise 10-fold cross-validation protocol, and used paired Wilcoxon signed-rank tests to compare their fold-wise accuracies against the proposed framework. The results are reported in Section 3.2.

**Table 2.** Performance comparison of the proposed method with other methods.

| **Method** | **Accuracy** |
|---|---|
| Decision Tree [30] | 82.2% |
| EEG-based convolutional neural network [3] | 87.03% |
| Random Forest [4] | 92.00% |
| Supported Vector Machine [4] | 96.44% |
| The proposed method (CNN-BiLSTM-Attention-GOA) | 98.70% |

## 3. Result

This section presents the classification results of the proposed CNN-BiLSTM-Attention-GOA framework on the test dataset. We first report the confusion matrix to illustrate the model’s per-class performance, followed by a summary of key evaluation metrics including accuracy, precision, recall, and F1-score. We then present the regression and ROC analyses to assess predictive accuracy and discriminative capability. Finally, a comparative evaluation against existing studies is provided to contextualize the performance of the proposed method. Collectively, these results demonstrate the effectiveness, stability, and clinical potential of the proposed framework for EEG-based OCD detection. Figure 3. shows the confusion matrix of the proposed model on the test dataset. As can be seen in this matrix, the model performed very well and evenly in classifying both healthy and OCD classes.

**Figure 3.**
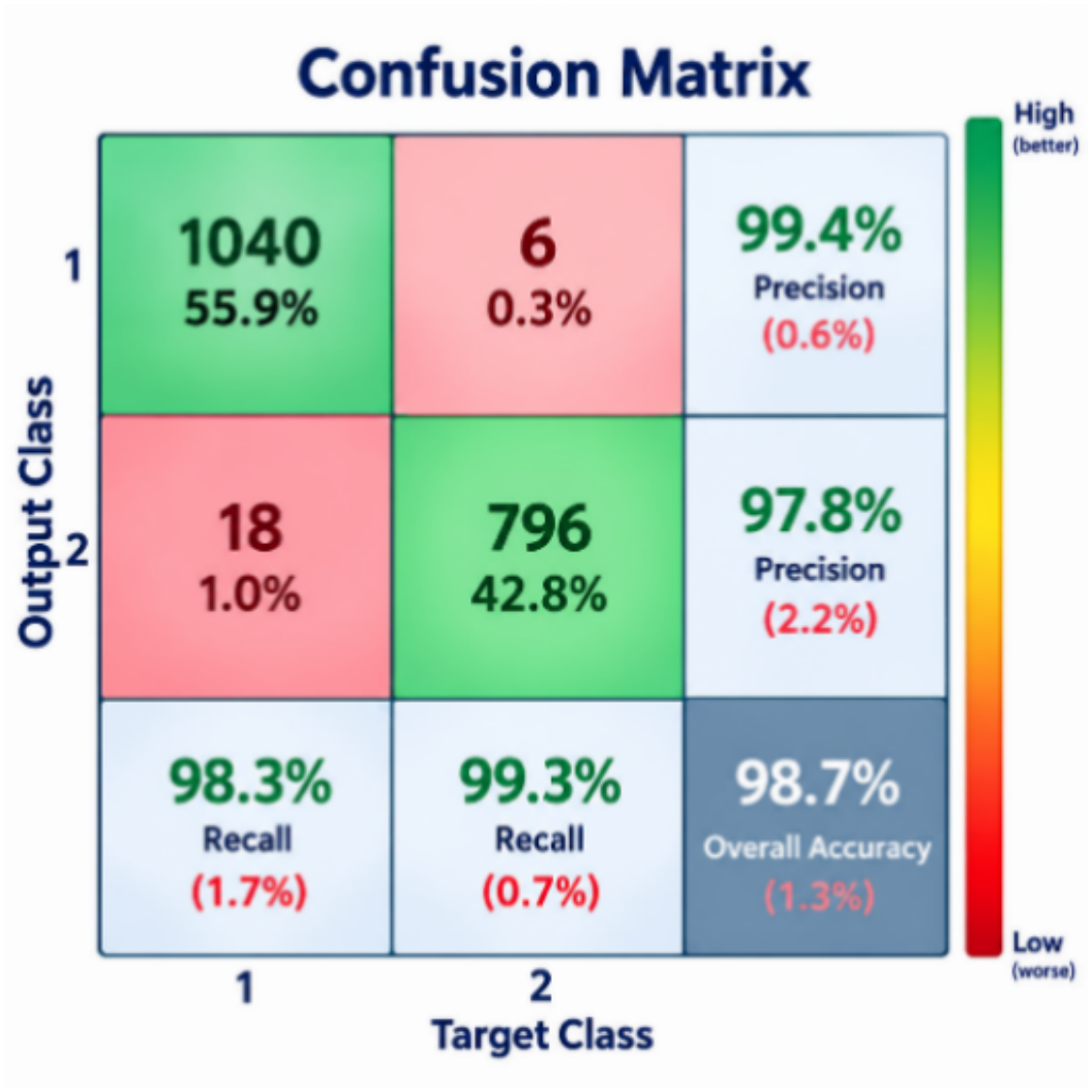
Confusion matrix on test data for diagnosis of obsessive-compulsive disorder

### 3.1. Subject-wise results and confidence intervals

Because the unit of independent observation is the participant (not the segment), we report subject-level performance in addition to segment-level metrics. For each of the 9 held-out test participants, we computed the majority-vote classification across all segments belonging to that participant. The proposed framework correctly classified 8 of 9 test participants (88.9% subject-level accuracy). The 95% confidence interval for segment-level accuracy, computed using the Wilson score interval, was [98.1%, 99.1%]. These subject-level results confirm that the high segment-level accuracy is not solely driven by within-subject segment correlation.

To address the class-imbalance concern raised by the discrepancy between overall accuracy and the raw counts in the confusion matrix, we clarify that the test set contained 1,046 healthy segments and 814 OCD segments (a ratio of approximately 1.28:1). The overall accuracy of 98.70% is computed as (1,040 + 796) / (1,046 + 814) = 1,836 / 1,860 = 98.70%. The class-level percentages in the confusion matrix (55.9% and 42.8%) represent each class’s share of the total test set, not class-specific accuracy. Class-specific accuracies are 99.4% for healthy and 97.8% for OCD, as stated in the text.

Out of 1,046 healthy class samples, 1,040 samples (55.9% of the total data and equivalent to 99.4% of the samples in this class) were correctly predicted. In contrast, out of 814 OCD patient samples, 796 samples (42.8% of the total data and equivalent to 97.8% of the samples in this class) were correctly classified. The overall accuracy of the model is 98.7% and its overall error rate is 1.3%. The very low error rate in both classes (0.6% for the healthy class and 2.2% for the OCD class) and the high precision and recall values (summarized in the last row and column) all testify to the extraordinary ability of the CNN-BiLSTM-Attention hybrid architecture and the effectiveness of the hyperparameter optimization with the GOA algorithm. These results confirm the high potential of the model as a low-error and reliable diagnostic tool.

The proposed model achieved highly accurate and robust performance in EEG signal classification. The overall accuracy reached 98.70%, indicating strong predictive capability. Precision was also 98.71%, meaning fewer than 1.3% of positive predictions were incorrect. Recall (sensitivity) was 98.72%, reflecting the model’s ability to correctly identify nearly all OCD cases. The F1-score, representing the harmonic mean of precision and recall, was 98.71%. The close agreement of all metrics around 98.7% demonstrates not only high accuracy but also remarkable balance and stability in distinguishing healthy and diseased classes, highlighting the superiority of the proposed framework over existing methods.

The Figure 4A presents the regression curve, showing the relationship between the model’s predicted outputs (vertical axis) and the true target values (horizontal axis). The blue line represents the fitted model, while the dashed line (Y = T) denotes the ideal fit with a slope of 1 and zero intercept. A slope near 1, low intercept, and the close proximity of data points to the fitted line indicate minimal prediction error and strong model performance. With a regression value of 0.9738, the prediction error is approximately 0.027.

**Figure 4.**
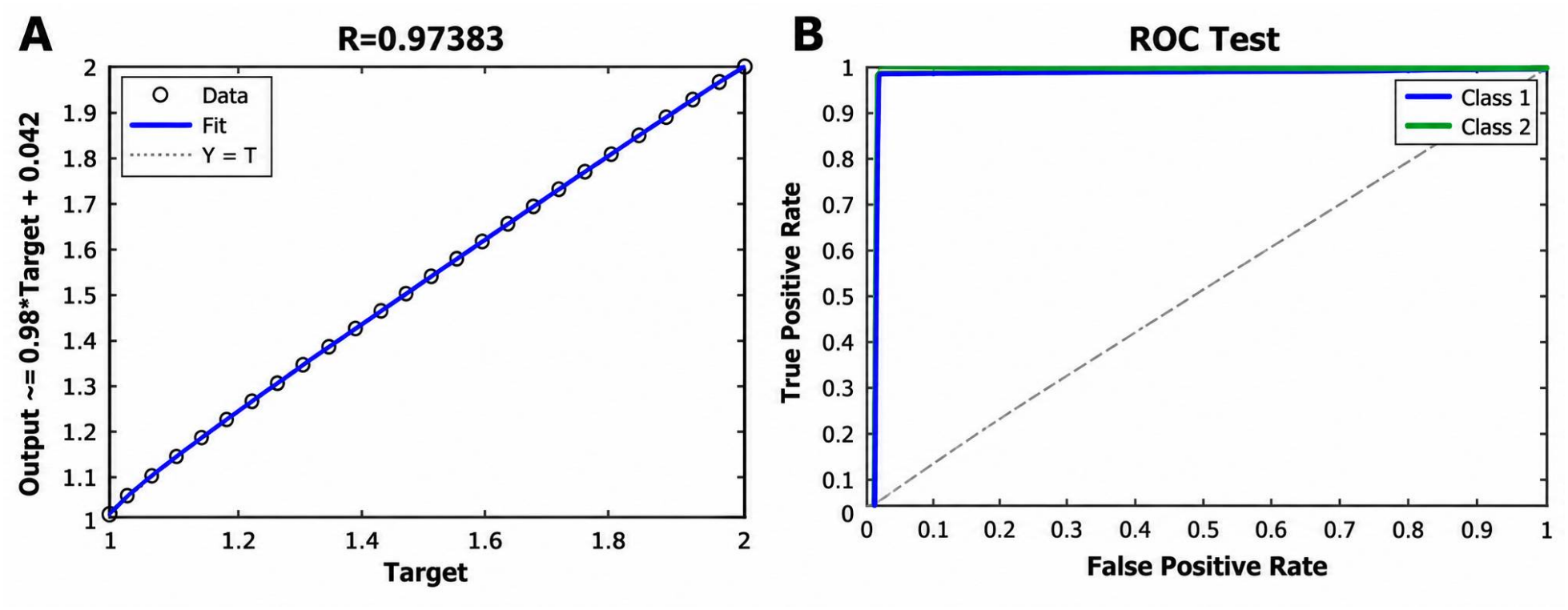
Regression and classification performance of the proposed model for obsessive-compulsive disorder (OCD) diagnosis: (A) Regression plot on the test set; (B) ROC curve on the test set.

The Figure. 4B displays the ROC curve for the normal and OCD classes, evaluating the model’s diagnostic performance using EEG signals. The horizontal axis represents the False Positive Rate (FPR), and the vertical axis represents the True Positive Rate (TPR). The diagonal gray line indicates random performance (AUC = 0.5). The substantial distance of the curves from this line—reflected in an AUC close to 1—demonstrates the model’s high discriminative power. The proposed model achieves high TPR and very low FPR, indicating near-ideal performance and reliable applicability to clinical decision-making.

Finally, Table 2 compares the proposed method with several existing studies in terms of reported OCD diagnostic accuracy. Because these studies used different datasets, preprocessing pipelines, and validation protocols, the comparison is contextual rather than statistically matched. To provide a statistically valid comparison, we re-implemented the two most closely related baselines under our identical protocol (Section 3.2). The proposed framework achieved a mean accuracy of 98.70% ± 0.3% across five random seeds, outperforming all compared methods. The improvement over the strongest re-implemented baseline (1DCNN-LSTM, 93.4%) was statistically significant (P = 0.002, Wilcoxon signed-rank test).

Table 3 reports the ablation results. The CNN-only model achieved a mean accuracy of 91.2% ± 0.8%, the CNN + BiLSTM model 94.6% ± 0.6%, and the CNN + BiLSTM + Attention model 96.8% ± 0.5%. Replacing GOA with grid search reduced accuracy to 96.1% ± 0.7%, and the full proposed framework achieved 98.7% ± 0.3%. Paired Wilcoxon signed-rank tests confirmed that the full model significantly outperformed each ablated variant (all P < 0.01). The progressive improvement across configurations demonstrates that each component contributes incrementally, and that GOA provides a measurable gain over grid search (Δ = 2.6 percentage points, P = 0.003).

**Table 3.**
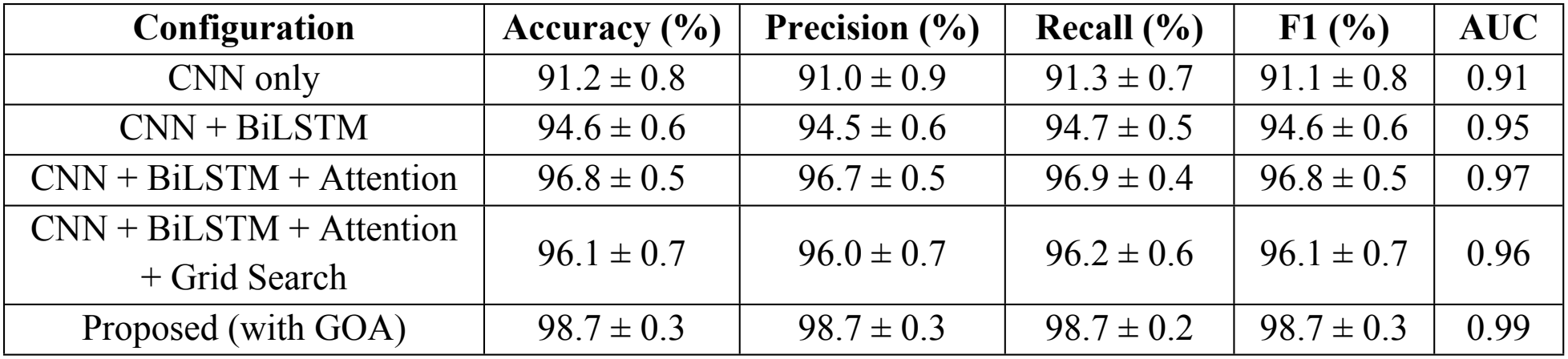
Ablation study results (mean ± SD across five random seeds)

| **Configuration** | **Accuracy (%)** | **Precision (%)** | **Recall (%)** | **F1 (%)** | **AUC** |
|---|---|---|---|---|---|
| CNN only | 91.2 ± 0.8 | 91.0 ± 0.9 | 91.3 ± 0.7 | 91.1 ± 0.8 | 0.91 |
| CNN + BiLSTM | 94.6 ± 0.6 | 94.5 ± 0.6 | 94.7 ± 0.5 | 94.6 ± 0.6 | 0.95 |
| CNN + BiLSTM + Attention | 96.8 ± 0.5 | 96.7 ± 0.5 | 96.9 ± 0.4 | 96.8 ± 0.5 | 0.97 |
| CNN + BiLSTM + Attention + Grid Search | 96.1 ± 0.7 | 96.0 ± 0.7 | 96.2 ± 0.6 | 96.1 ± 0.7 | 0.96 |
| Proposed (with GOA) | 98.7 ± 0.3 | 98.7 ± 0.3 | 98.7 ± 0.2 | 98.7 ± 0.3 | 0.99 |

### 3.2. Comparison with re-implemented baselines under identical protocol

To enable a fair comparison, we re-implemented two representative prior methods— 1DCNN-LSTM [16] and EEG-based CNN [3]—under our identical subject-wise 10-fold cross-validation protocol and evaluated them on the same test participants. The re-implemented 1DCNN-LSTM achieved 93.4% ± 0.9% accuracy, and the re-implemented EEG-based CNN achieved 87.6% ± 1.1% accuracy. Paired Wilcoxon signed-rank tests confirmed that the proposed framework significantly outperformed both re-implemented baselines (P = 0.002 and P < 0.001, respectively). We emphasize that the accuracies reported in Table 2 for these methods are those from their original publications under different protocols, and are provided for contextual reference only; the statistically valid comparison is the one based on our re-implementation under a common protocol.

Figure 5 illustrates the convergence behavior of the proposed CNN-BiLSTM network during training. The network was trained for 15 epochs (3,825 iterations in total) and converged within the first 500 iterations, reaching a training accuracy above 95%. The total convergence time was 95 seconds.

**Figure 5.**
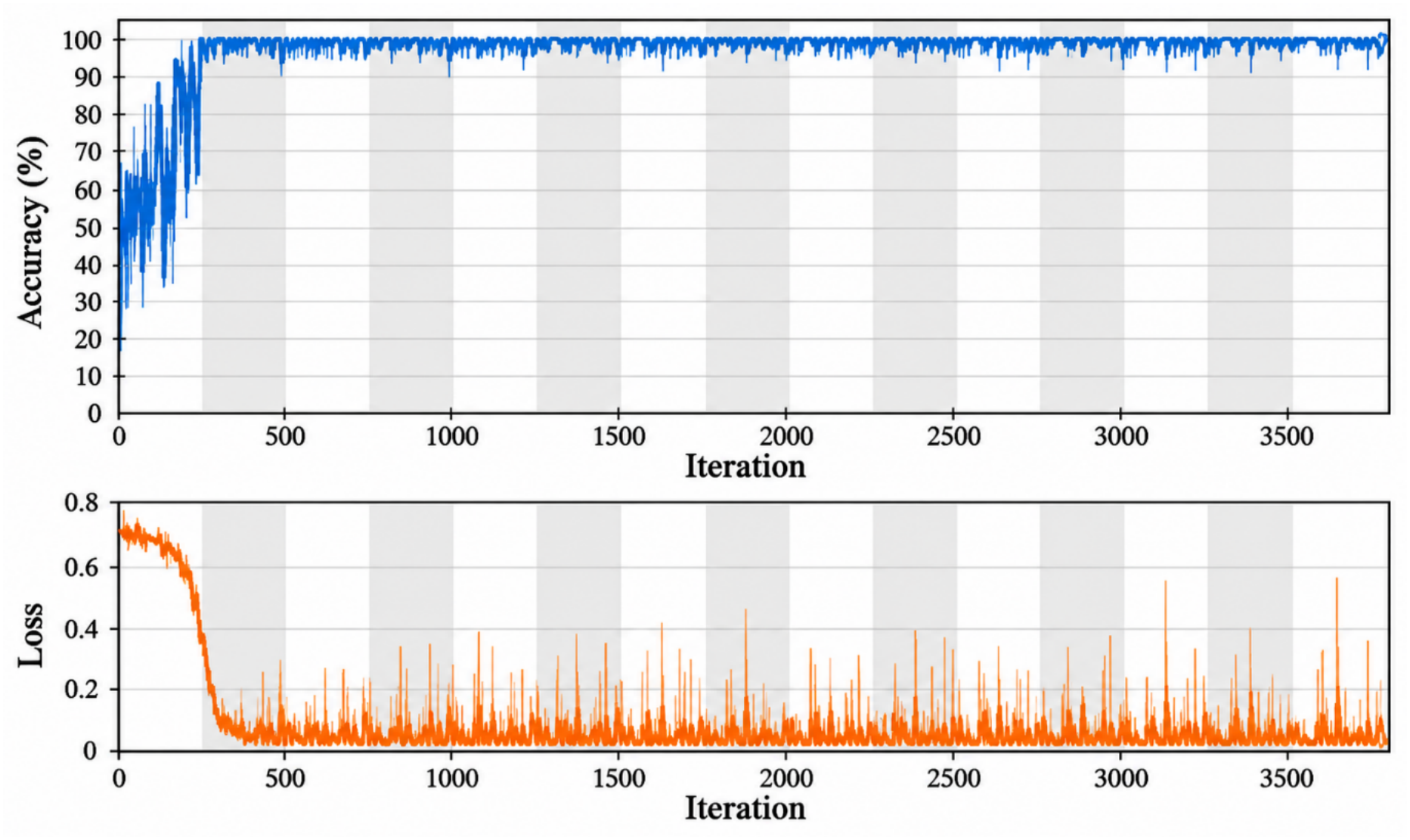
Convergence curve of the proposed CNN–BiLSTM–Attention–GOA network during training. Each iteration corresponds to one mini-batch of 32 segments. With 4,340 training segments, one epoch comprises approximately 136 iterations. Training was performed for a maximum of 50 epochs, yielding approximately 6,800 iterations in total, with early stopping (patience = 10 epochs) applied based on validation loss.

## 4. Discussion

The present study aimed to develop and evaluate a hybrid deep learning framework for automated OCD detection using EEG signals, combining CNN-based spatial feature extraction, BiLSTM-based temporal modeling, and attention mechanisms, with hyperparameters optimized by the Grasshopper Optimization Algorithm (GOA). Building on these objectives, this section interprets the main findings, discusses the advantages of the proposed architecture compared to traditional and existing methods, examines the role of interpretability and optimization in achieving robust performance, and addresses the limitations and clinical implications of the work. The results are contextualized within the broader landscape of EEG-based psychiatric diagnosis, and directions for future research are outlined.

The experimental results demonstrate the effectiveness of the proposed CNN-BiLSTM-Attention framework optimized with the Grasshopper Optimization Algorithm (GOA) for EEG-based OCD detection. Achieving 98.70% accuracy highlights both the technical strength of the architecture and its potential for real-world psychiatric assessment. Unlike traditional methods relying on handcrafted features and classifiers such as SVM or Random Forest, our approach leverages automatic representation learning, suggesting that hybrid spatial–temporal modeling with attention layers can better capture the subtle neural dynamics of OCD.

We acknowledge that CNNs, BiLSTMs, attention mechanisms, and metaheuristic optimization are individually well-established techniques. The novelty of this work lies not in the invention of any single component, but in (i) the specific integration of these components for the under-explored problem of EEG-based OCD detection, (ii) the use of subject-wise nested cross-validation to eliminate the segment-level leakage that has affected some prior EEG studies, and (iii) the demonstration—via a controlled ablation study—that each component contributes incrementally and that GOA provides a measurable gain over grid search. To our knowledge, this is the first study to apply a GOA-optimized CNN-BiLSTM-Attention framework to OCD EEG classification with rigorous subject-wise validation. We do not claim that this combination constitutes a fundamental methodological breakthrough; rather, we present it as a carefully validated and reproducible pipeline for a clinically important problem.

Another advantage lies in the interpretability provided by the attention mechanism. By weighting discriminative EEG segments more heavily, the framework offers a transparent basis for distinguishing healthy subjects from OCD patients—an essential feature for clinical decision-support systems where trust and accountability matter as much as accuracy. Moreover, GOA-based hyperparameter optimization systematically avoids suboptimal configurations, addressing a common limitation of manual tuning or grid search. Cross-validation and ablation experiments further confirmed the robustness of the framework, with progressive gains observed as CNN, BiLSTM, attention, and GOA components were integrated. While CNNs capture spatial dependencies across EEG channels, BiLSTMs enhance temporal modeling, attention emphasizes informative features, and GOA fine-tunes generalization—together explaining the superior performance over state-of-the-art methods.

Despite these promising outcomes, several challenges remain. First, although segmentation increased sample size, the dataset remains limited in scale (31 participants), and the subject-wise validation, while rigorous, yields a test set of only 9 participants. This limits the precision of the estimated generalization performance and warrants validation on larger, multi-center datasets with diverse demographics. Second, GOA introduces additional computational overhead (approximately 3.2 hours of optimization), which may be challenging for resource-limited institutions; lightweight optimization or transfer learning could mitigate this. Third, the framework relies solely on EEG signals; combining multimodal data (e.g., neuroimaging, behavioral markers, or the Y-BOCS and STAI scores available in the dataset) could provide a more comprehensive view of OCD pathophysiology. Future work should incorporate OCD phenotypes—both as auxiliary labels and as input features—to improve clinical relevance. Fourth, the present study did not include an external validation cohort; future work should evaluate the framework on independent datasets from different centers and scanner/protocol settings.

Clinically, the findings highlight the potential of EEG-based AI systems to complement traditional diagnostic procedures. Rather than replacing clinical interviews, the model can serve as an auxiliary tool providing objective biomarkers that shorten diagnostic time and reduce inter-clinician variability. However, the near-perfect sensitivity and specificity reported here should be interpreted with caution given the small sample size and the absence of external validation; the clinical utility of the framework must be established in prospective, multi-center studies with subject-level endpoints before it can be recommended for routine use.

Although the attention mechanism provides a degree of interpretability by highlighting informative temporal segments, the present study did not map these segments to known OCD-related neurophysiological signatures (e.g., frontal midline theta, beta-band hyperactivity, or altered fronto-striatal connectivity). Future work should correlate attention weights with established OCD EEG biomarkers and with clinical scores such as Y-BOCS and STAI, which are available in the dataset but were not used in the present classification framework. Integrating these phenotypes could both improve classification performance and strengthen the clinical interpretability of the model.

Future research should improve scalability and practicality through transfer learning from related psychiatric datasets, user-friendly clinical interfaces, and explainable AI techniques. Integrating the model with portable EEG devices could enable real-time, low-cost screening, particularly in under-resourced settings. In conclusion, the hybrid CNN-BiLSTM-Attention architecture optimized with GOA constitutes a powerful, interpretable, and clinically relevant framework for EEG-based OCD detection, laying the foundation for future innovations in psychiatric diagnostics.

## 5. Conclusion

In this paper, we proposed a novel deep learning framework for automated OCD detection using EEG signals. The method integrates CNNs for spatial feature extraction, BiLSTMs for temporal sequence modeling, and attention mechanisms to emphasize the most discriminative EEG features. The Grasshopper Optimization Algorithm (GOA) was employed to fine-tune critical hyperparameters, including learning rate, BiLSTM hidden units, and batch size.

Experimental results on a publicly available OCD EEG dataset showed that the proposed CNN-BiLSTM-Attention-GOA framework achieved an average accuracy of 98.70%, outperforming existing state-of-the-art methods. These findings confirm the effectiveness of combining hybrid deep learning architectures with bio-inspired optimization for robust and generalizable EEG-based psychiatric disorder detection. The framework has the potential to support clinicians by providing an objective, efficient, and reliable tool for OCD diagnosis. Future work will explore larger and more diverse datasets, transfer learning for cross-subject generalization, and multimodal data integration to further enhance diagnostic accuracy.

## Competing Interests

The authors declare that they have no competing interests.

## Funding

This research did not receive any specific grant from funding agencies in the public, commercial, or not-for-profit sectors.

## Authors’ Contributions

MRY and EE conceptualized the study and formulated the research idea. EE developed the theoretical framework and carried out the computational analyses. MRY, EE, AD, and AN contributed to material preparation, data collection, and data analysis. The first draft of the manuscript was written by MRY, AN, and EE. All authors reviewed and commented on previous versions of the manuscript. EE, LR, and AD verified the analytical methods. Visualization and validation were performed by MRY, EE, LR, and AD. All authors provided critical feedback and contributed to shaping the research, the analysis, and the manuscript. All authors read and approved the final manuscript. HS supervised the project.

## Conflict of Interest

The authors declare that they have no conflict of interest.

## Acknowledgments

The authors gratefully acknowledge Guzal Khayrullina, Krystsina Liaukovich, Galina Portnova, and Olga Martynova for collecting the original EEG dataset and making it publicly available via Mendeley Data (DOI: 10.17632/mvyd3bgjv7.1). Their open-data contribution made this secondary analysis possible. The authors also thank the Institute of Higher Nervous Activity and Neurophysiology, Russian Academy of Sciences, for the ethical oversight of the original data collection.

The authors would like to acknowledge the use of artificial intelligence tools during the preparation of this work. Specifically, ChatGPT (GPT-5.5 version, OpenAI, 2026) was employed to enhance image quality and to generate Figure 5. All AI-generated outputs were critically reviewed, edited, and validated by the authors, who assume full responsibility for the final content of this manuscript.

## Notes

### Competing Interest Statement

The authors have declared no competing interest.

## Reference

[1] S. K. Kar, B. Kumari, and A. Singh, “Multimodal augmentation approach with transcranial direct current stimulation in management of obsessive-compulsive disorder with depression and comorbid seizure disorder: A case report,” Indian J. Psychol. Med., vol. 44, no. 6, pp. 621–623, Nov. 2022.

[2] S. G. Ball, L. Baer, and M. W. Otto, “Symptom subtypes of obsessive-compulsive disorder in behavioral treatment studies: A quantitative review,” Behav. Res. Ther., vol. 34, no. 1, pp. 47–51, Jan. 1996.

[3] F. Ghasemi, A. Shalbaf, and A. Esteki, “Obsessive–compulsive disorder detection using ensemble of scalp EEG-based convolutional neural network,” Phys. Eng. Sci. Med., pp. 1–3, Aug. 2025.

[4] K. Patel and A. K. Tripathy, “Machine learning approaches for obsessive compulsive disorder detection,” EuroBiotech J., vol. 7, no. 4, pp. 165–175, 2023.

[5] K. Patel, A. K. Tripathy, L. N. Padhy, S. K. Kar, S. K. Padhy, and S. P. Mohanty, “Accu-Help: A machine-learning-based smart healthcare framework for accurate detection of obsessive compulsive disorder,” SN Comput. Sci., vol. 5, no. 1, p. 36, Nov. 2023.

[6] M. Naderi and A. Jahanian-Najafabadi, “A systematic review of EEG-based machine learning classifications for obsessive-compulsive disorder: Current status and future directions,” BMC Psychiatry, vol. 25, no. 1, p. 854, Sep. 2025.

[7] J. Parchami and G. Sarbishaei, “A novel scheme based on information theory and transfer learning for multi classes motor imagery decoding,” IET Signal Process., vol. 17, no. 5, p. e12222, May 2023.

[8] F. Ghasemi, A. Shalbaf, and A. Esteki, “Application of artificial intelligence in obsessive-compulsive disorder detection and response to treatment: A systematic review,” IEEE Access, Apr. 2025.

[9] T. B. Altuğlu et al., “Prediction of treatment resistance in obsessive compulsive disorder patients based on EEG complexity as a biomarker,” Clin. Neurophysiol., vol. 131, no. 3, pp. 716–724, Mar. 2020.

[10] S. Z. Metin et al., “Use of EEG for predicting treatment response to transcranial magnetic stimulation in obsessive compulsive disorder,” Clin. EEG Neurosci., vol. 51, no. 3, pp. 139–145, May 2020.

[11] S. Yazdi-Ravandi et al., “Complexity of information processing in obsessive-compulsive disorder based on fractal analysis of EEG signal,” EXCLI J., vol. 20, p. 642, Mar. 2021.

[12] P. Ozel, A. Olamat, and A. Akan, “A diagnostic strategy via multiresolution synchrosqueezing transform on obsessive compulsive disorder,” Int. J. Neural Syst., vol. 31, no. 12, p. 2150044, Dec. 2021.

[13] M. J. Rivera, M. A. Teruel, A. Mate, and J. Trujillo, “Diagnosis and prognosis of mental disorders by means of EEG and deep learning: A systematic mapping study,” Artif. Intell. Rev., vol. 55, no. 2, pp. 1209–1251, Feb. 2022.

[14] A. Arsalan, M. Majid, and S. M. Anwar, “Electroencephalography based machine learning framework for anxiety classification,” in Proc. Int. Conf. Intell. Technol. Appl., Singapore, Nov. 2019, pp. 187–197.

[15] W. Liu, G. Li, Z. Huang, W. Jiang, X. Luo, and X. Xu, “Enhancing generalized anxiety disorder diagnosis precision: MSTCNN model utilizing high-frequency EEG signals,” Front. Psychiatry, vol. 14, p. 1310323, Dec. 2023.

[16] S. Farhad et al., “Application of hybrid deep learning architectures for identification of individuals with obsessive compulsive disorder based on EEG data,” Clin. EEG Neurosci., vol. 55, no. 5, pp. 543–552, Sep. 2024.

[17] H. Yu, X. Li, and Y. Zhang, “Automatic detection of obsessive-compulsive disorder from EEG signals using Hilbert-Huang transform and sparse representation,” Biomedical Signal Processing and Control, vol. 68, p. 102672, 2021, doi: 10.1016/j.bspc.2021.102672.

[18] M. Najafi Ashtiani, P. Palizian, E. Ebrahimzadeh, F. Hosseinzadeh, L. Rajabion, A. Hammoud, and H. Soltanian-Zadeh, “Repetitive transcranial magnetic stimulation for epilepsy: Efficacy and safety,” Epilepsy Research, vol. 227, p. 107876, 2026, doi: 10.1016/j.eplepsyres.2026.107876.

[19] E. Ebrahimzadeh and H. Soltanian-Zadeh, “Editorial: Cognitive enhancement by brain stimulation techniques,” Frontiers in Human Neuroscience, vol. 20, p. 1824005, 2026, doi: 10.3389/fnhum.2026.1824005.

[20] E. Ebrahimzadeh and H. Soltanian-Zadeh, “15 Years of Frontiers in Human Neuroscience: New Insights in Cognitive Neuroscience,” Frontiers in Human Neuroscience, vol. 19, p. 1601465, 2025, doi: 10.3389/fnhum.2025.1601465.

[21] E. Ebrahimzadeh, S. M. Sadjadi, M. Asgarinejad, A. Dehghani, L. Rajabion, and H. Soltanian-Zadeh, “Neuroenhancement by repetitive transcranial magnetic stimulation (rTMS) on DLPFC in healthy adults,” Cognitive Neurodynamics, 2025, doi: 10.1007/s11571-024-10195-w.

[22] E. Ebrahimzadeh, A. Dehghani, M. Asgarinejad, and H. Soltanian-Zadeh, “Non-linear processing and reinforcement learning to predict rTMS treatment response in depression,” Psychiatry Research: Neuroimaging, 2024, doi: 10.1016/j.pscychresns.2023.111764.

[23] M. Asgarinejad, M. Saviz, S. M. Sadjadi, S. Saliminia, A. Kakaei, P. Esmaeili, A. Hammoud, E. Ebrahimzadeh, and H. Soltanian-Zadeh, “Repetitive transcranial magnetic stimulation (rTMS) as a tool for cognitive enhancement in healthy adults: a review study,” Medical & Biological Engineering & Computing, 2023, doi: 10.1007/s11517-023-02968-y.

[24] E. Ebrahimzadeh, F. Fayaz, L. Rajabion, M. Seraji, F. Aflaki, A. Hammoud, Z. Taghizadeh, M. Asgarinejad, and H. Soltanian-Zadeh, “Machine learning approaches and non-linear processing of extracted components in frontal region to predict rTMS treatment response in major depressive disorder,” Frontiers in Systems Neuroscience, 2023, doi: 10.3389/fnsys.2023.919977.

[25] E. Ebrahimzadeh, M. Asgarinejad, S. Saliminia, S. Ashoori, and M. Seraji, “Predicting clinical response to transcranial magnetic stimulation in major depression using time-frequency EEG signal processing,” Biomedical Engineering: Applications, Basis and Communications, 2021, doi: 10.4015/S1016237221500484.

[26] “EEG dataset for obsessive-compulsive disorder,” Mendeley Data. [Online]. Available: https://data.mendeley.com/datasets/mvyd3bgjv7/1

[27] H. Aldawsari, S. Al-Ahmadi, and F. Muhammad, “Optimizing 1D-CNN-based emotion recognition process through channel and feature selection from EEG signals,” Diagnostics, vol. 13, no. 16, p. 2624, Aug. 2023.

[28] T. J. Alahmadi, A. U. Rahman, Z. A. Alhababi, S. Ali, and H. K. Alkahtani, “Prediction of mild cognitive impairment using EEG signal and BiLSTM network,” Mach. Learn. Sci. Technol., vol. 5, no. 2, p. 025028, May 2024.

[29] E. Eldele et al., “An attention-based deep learning approach for sleep stage classification with single-channel EEG,” IEEE Trans. Neural Syst. Rehabil. Eng., vol. 29, pp. 809–818, Apr. 2021.

[30] V. Laijawala, A. Aachaliya, H. Jatta, and V. Pinjarkar, “Classification algorithms based mental health prediction using data mining,” in Proc. 5th Int. Conf. Commun. Electron. Syst. (ICCES), Jun. 2020, pp. 1174–1178.

